# Two-stage Dynamic Control Enabled by Computationally Designed Nanobody Based Enzyme Inhibitors

**DOI:** 10.64898/2026.12.01.768171

**Authors:** Yeonseo Kim, Payel Sarkar, Cadmus Yeo, Max Golovsky, Michael D. Lynch

## Abstract

Two-stage dynamic metabolic regulation optimizes biosynthesis by decoupling growth from product synthesis, but current abundance-based controls lack fine resolution and portability. To address this, we report a protein-level regulatory strategy using computationally designed nanobodies (VHHs) as enzyme inhibitors to modulate catalytic activity directly without altering protein abundance. Using glucose 1-dehydrogenase (Gdh) as a model system in *E. coli*, candidate VHHs targeting key functional epitopes (substrate, catalytic, and cofactor sites) were generated via the RFantibody framework and prioritized through *in silico* molecular dynamics and energetic ranking. Nine lead candidates were successfully expressed and tested. The top VHH effectively replaced abundance-based control, enabling equivalent two-stage production of *myo*-inositol in 2-stage microfermentations. This work establishes a versatile, programmable framework for direct enzymatic control with broad applications in metabolic engineering.

## Introduction

Dynamic metabolic control has emerged as a strategy in metabolic engineering, enabling the temporal or conditional optimization of cellular metabolism.^1^ Rather than relying solely on static pathway configurations, dynamic control architectures allow metabolic flux to be modulated in response to intracellular states, environmental cues, or specific physiological phases.^2–4^ Whether implemented to manage metabolic burden, prevent precursor drain, or optimize resource allocation, dynamic regulation provides a powerful framework for enhancing the performance of microbial cell factories.^5–7^

Despite significant advancements, conventional dynamic control strategies remain predominantly abundance-based, operating primarily at the level of gene transcription, mRNA stability, or protein turnover.^1,8^ Common methodologies include inducible promoter systems, transcriptional repression tools such as CRISPR interference, and targeted protein degradation pathways utilizing specific peptide tags coupled to endogenous protease complexes^2,8,9^ While these abundance-based mechanisms provide essential temporal control, they possess intrinsic limitations. Altering protein concentration rather than direct catalytic velocity lacks the fine-resolution modulation required for continuous, rheostat-like tuning of metabolic flux. Furthermore, relying on transcriptional or proteolytic turnover introduces inherent kinetic lags, and the dependence on host-specific regulatory machinery can restrict the portability of these systems across diverse microbial hosts.

To address these challenges, shifting toward post-translational regulatory modalities that modulate enzyme activity directly—rather than altering protein abundance—represents a compelling alternative. (**Figure 1a**) Computationally designed protein binders, particularly single-domain antibodies or nanobodies (VHHs), offer a uniquely versatile platform for achieving this direct enzymatic control.^10–12^ Because VHHs can be engineered with high specificity to recognize structural surfaces, substrate-binding pockets, and catalytic active sites on target enzymes, they can be deployed to inhibit or modulate catalytic activity without requiring the degradation or transcriptional suppression of the underlying protein pool.^11,12^ This direct biophysical intervention bypasses the kinetic lags associated with protein synthesis and turnover, providing a rapid and self-contained mechanism for modulating metabolic pathways independently of complex cellular protein degradation or gene silencing machinery.^13,14^

**Figure 1:**
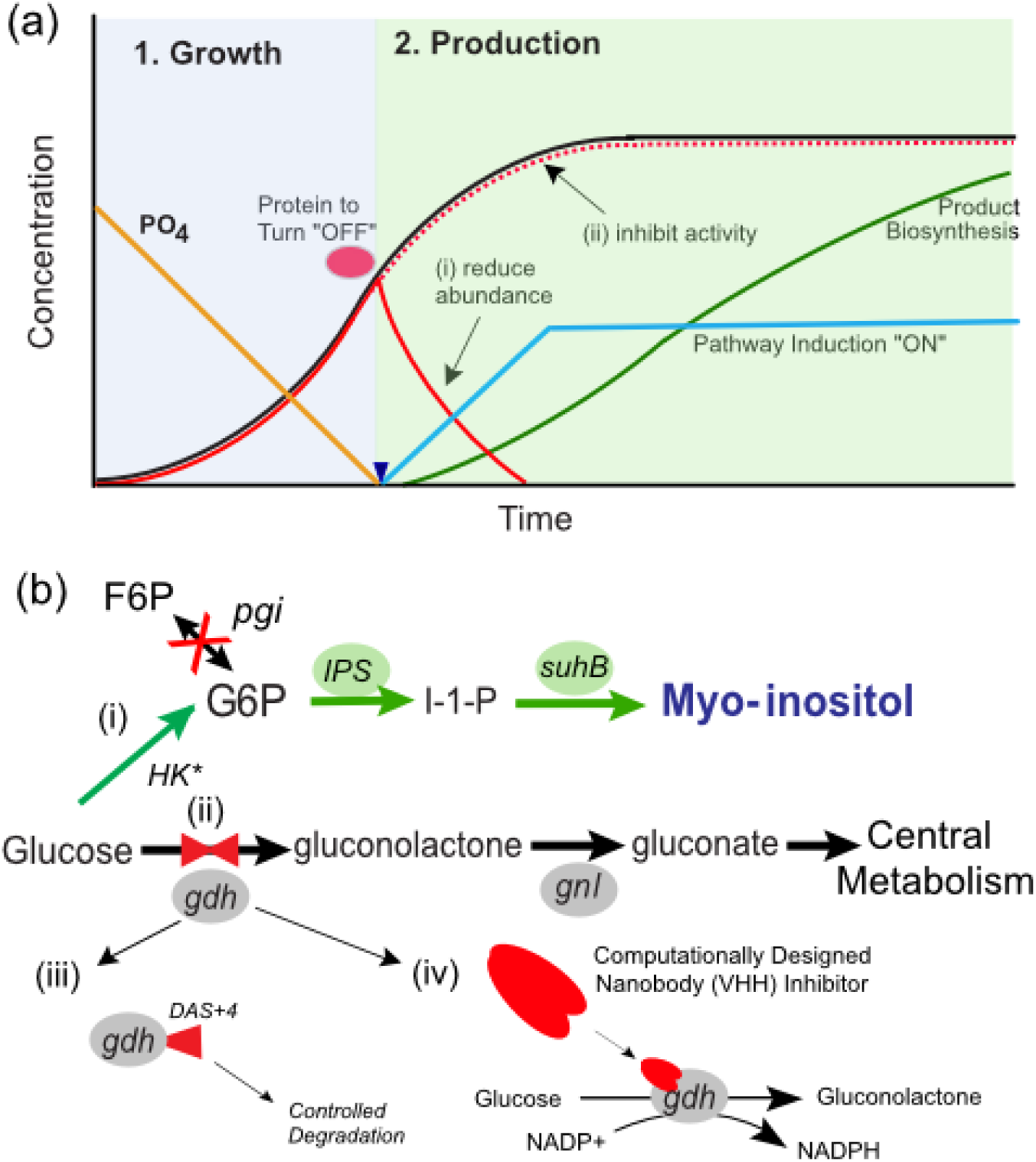
a) Two-stage Dynamic Control Enabled by Enzyme Inhibition. In this two-stage dynamic metabolic control system, phosphate functions as a limiting nutrient. Cellular consumption during the growth phase depletes phosphate (orange), triggering the transition to a stationary production phase. This depletion induces the expression of a biosynthetic pathway (bue), enabling product biosynthesis (green). In parallel the depletion of phosphate acts as a regulatory switch enabling dynamic control over a target enzyme (red). Reductions in activity of the target enzyme rewires the metabolic network allowing for improved product biosynthesis. Our previous work has focused on reducing concentrations (or the abundance) of the target enzymes by inducible gene silencing and/or proteolysis (solid red line). In this work we enable reduced target activity (red dashed line) through the expression of computationally designed inhibitors that bind to the target. b) Optimal two-stage myo-inositol production enabled by computationally designed VHH based inhibitors. We are leveraging strain with a gluconate-bypass (GBP) of central metabolism, where glucose is initially oxidized to gluconolactone via glucose dehydrogenase (Gdh) and subsequently converted to gluconate to fuel central metabolism and biomass formation. Upon phosphate depletion, the cells transition into the stationary production phase, where the myo-inositol biosynthetic pathway is induced (i). Using the previously established two-stage dynamic control approach (iii), a C-terminal DAS+4 degron tag is used to enable proteolytic degradation of Gdh upon the low phosphate induction of the SspB chaperone. In the VHH-driven control strategy (iv), phosphate depletion instead triggers the expression of a computationally designed nanobody (VHH) inhibitor that binds Gdh and restricts its activity. Reduction of Gdh function minimizes competitive carbon utilization and redirects glucose-derived carbon toward glucose-6-phosphate (G6P) and the downstream myo-inositol biosynthetic pathway, enabling higher rates of production.

To establish and validate this protein-level regulatory platform, *myo*-inositol (MI) biosynthesis in *Escherichia coli* serves as an ideal initial test system. Microbial MI production requires high intracellular levels of glucose-6-phosphate (G6P). Traditionally, high G6P pools have been achieved by deleting phosphoglucose isomerase (*pgi*); however, this disrupts central carbon metabolism and necessitates complex carbon co-feeding strategies, such as glycerol supplementation, to support robust cell growth. Recently, we developed a gluconate-bypass (GBP) central metabolic architecture that reroutes glucose oxidation via glucose dehydrogenase (Gdh) to gluconate and 6-phosphogluconate, enabling robust growth on glucose as the sole carbon source without requiring glycerol co-feeding.^15,16^ This central metabolic architecture enables a deletion of phosphoglucose isomerase (*pgi*) without causing any growth defect. This metabolic architecture is illustrated in **Figure 1b**.

Crucially, within this GBP architecture, glucose dehydrogenase (Gdh) acts as the critical metabolic valve that partitions carbon flux between central oxidation and G6P synthesis. Our recent work has demonstrated that implementing two-stage dynamic control over Gdh, combined with optimizing G6P biosynthesis by expressing a feedback resistant hexokinase and deleting *pgi*, successfully resolves the historic tradeoff between growth and precursor availability, enabling high MI titers and high production-phase yields **Figure 1b**.^15^ Building upon this validated physiological framework, we utilize Gdh as a model enzyme to develop and implement a programmable, VHH-based enzyme inhibitor. In this work, VHHs were selected as the primary binder modality due to their high specificity and structural stability. In addition, our lab has previously developed a two-stage dynamic control platform enabling scalable cytoplasmic expression of VHHs in *E. coli*, providing an established experimental system for evaluating intracellular binder function.^4^ By combining generative design frameworks with molecular dynamics simulations and *in-silico* epitope targeting, this study establishes a robust platform for direct, post-translational enzymatic control within advanced metabolic engineering pipelines.

## Results

We first sought to initially identify a VHH scaffold that expresses solubly in the native reductive *E. coli* cytoplasm. We have previously reported the use of dynamic control to switch the reductive cytoplasm to an oxidative state during stationary phase concomitant with protein expression.^4^ This approach has allowed for increased soluble expression of a variety of disulfide-containing VHH candidates. The requirement of an oxidative cytoplasm to implement VHH dependent enzyme inhibitions causes an extra layer of complexity that we ideally could avoid, if we could use a stable VHH scaffold more likely to express solubility even in a reductive cytoplasm. To this goal we landed upon the monomer VHH component of the biologic caplacizumab. Caplacizumab is a dimer of two identical VHH domains which we were able to express in a native reductive cytoplasm. This scaffold is moderately thermostable and pH stable and so we first confirmed that the individual VHH domains can also be expressed in a reductive cytoplasm as shown in **Supplemental Figure S1.**

We next sought to implement a computational pipeline for VHH design, as illustrated in **Figure 2a**. This focuses on establishing a proof-of-concept framework in which Gdh-targeting VHHs are generated, evaluated for structural and energetic plausibility, and subsequently tested for their ability to interfere with enzyme activity. First, three target epitopes on the Gdh structure were selected based on a literature review. ^17,18^ These included the substrate binding pocket (site A), proton accepting site (site B), and NAD(P)^+^ binding pocket (site C) as illustrated in **Figure 2b-c**. For each epitope, 300 candidate binders were generated using the RFantibody framework^19^. These 900 raw designs were then subjected to computational filtration to identify candidates likely to form stable protein–protein interfaces. Initial down-selection was performed using 20ps Molecular Dynamics simulation to relieve minor steric clashes, where the resultant trajectory was subjected to MM/GBSA binding energy estimation, yielding a relative ranking of predicted binding free energies across the design pool. ^20,21^ These results are given in **Figure 3a**. For candidates with the lowest estimated binding free energies, time-dependent dynamic behavior of protein–protein interfaces was captured with 10ns explicit-solvent MD simulations, where the structural integrity of the predicted complexes was evaluated **Figure 3b**.^22^ The goal of this stage was to further support that the selected complexes maintained their intended structural and interface properties over time. Global Cα RMSD was used to quantify backbone deviations from the initial modeled structure, with a stable complex typically exhibiting an initial increase followed by a plateau, generally within 0.2–0.3 nm. This threshold is widely used as an indicator of successful equilibration without significant distortion.^23^ Simultaneously, radius of gyration (ΔRg) was tracked to assess global compactness and detect large-scale conformational changes or unfolding events. A deviation of less than 5% relative to the starting structure was used as a benchmark to ensure that both the Gdh target and the VHH binder each retained their starting fold and that the complex did not expand or partially dissociate ^24^.

**Figure 2:**
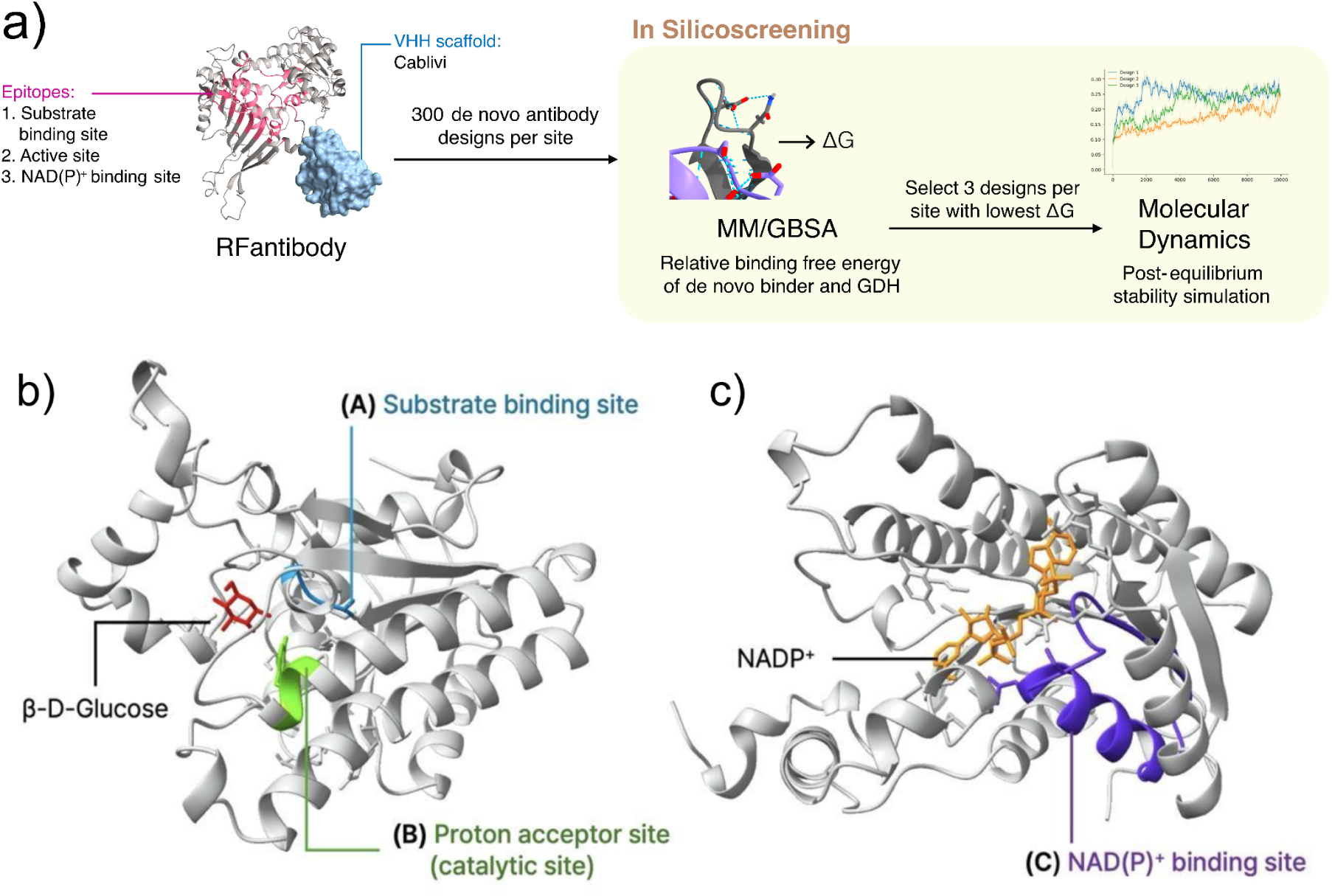
a) Overview of computational protein inhibitor development pipeline. *De novo* VHH binders targeting three Gdh epitopes (substrate-binding, active, and NAD(P)^+^-binding sites) were generated using RFantibody and screened *in silico* through MM/GBSA binding energy estimation and molecular dynamics simulations. (b) Structural model of Gdh highlighting the substrate binding site (site A) and the active site (site B). The bound β-D-glucose molecule is shown in red, indicating the substrate-binding region. The catalytic proton acceptor site is highlighted in green. (c) Structural model of Gdh highlighting the location of the NAD(P)⁺ binding site (site C), shown with the bound NAD(P)⁺ cofactor in orange. The region targeted for binder design is highlighted in purple.

**Figure 3:**
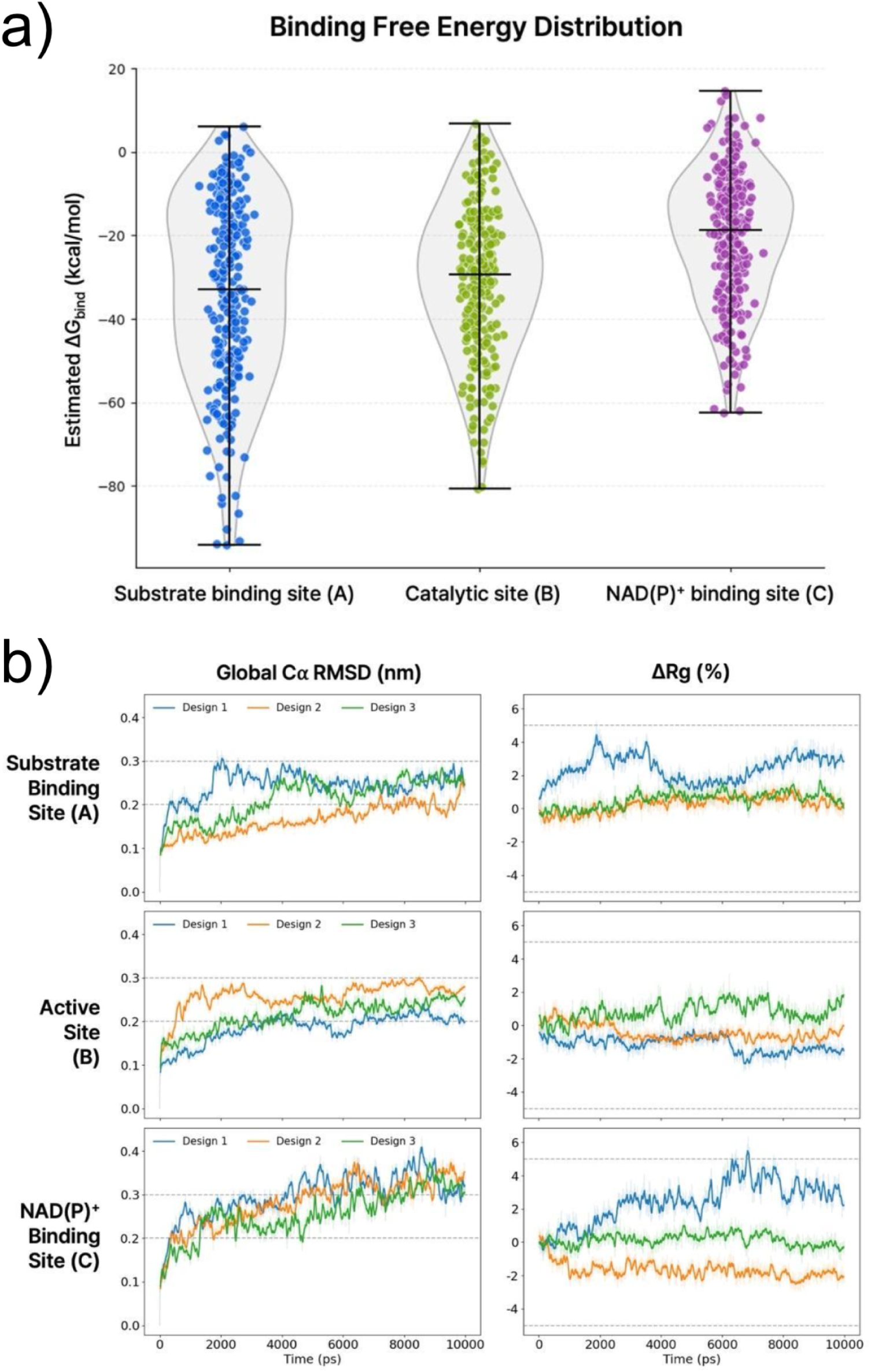
a) Energetic landscape of *de novo* VHH binders across the three targeted Gdh epitopes. Violin plots show the MM/GBSA-estimated binding free energy (ΔG_bind_) for all 900 designed VHH–Gdh complexes. Individual points represent single designs, while horizontal bars indicate the median and interquartile ranges of each distribution. b) Molecular dynamic analysis of selected VHH–Gdh complexes targeting sites A, B, and C. Global Cα RMSD (left column) and change in radius of gyration (ΔRg) (right column) are shown over the 10 ns simulation trajectories for the three top-ranked designs from each target site. Dashed horizontal lines indicate the approximate stability ranges used as reference guidelines in this study (0.2–0.3 nm for RMSD and ±5% for ΔRg), serving as non-strict thresholds for interpreting structural stability.

Designs targeting site A and site B exhibited clear equilibration during the simulation trajectories. In these cases, Cα RMSD values increased during the initial relaxation phase and subsequently plateaued within the expected range of approximately 0.2–0.3 nm, indicating stabilization of the predicted binding configurations. These results suggest that the designed interfaces at sites A and B are structurally compatible with the enzyme surface and capable of maintaining stable interactions over the simulation timescale. Following the computational design and preliminary *in silico* validation, initial experimental assays were conducted to evaluate the performance of the nine lead VHH candidates (3 per target epitope). The experimental validation focused on two key questions. First, whether the designed VHH binders could be expressed and maintain solubility in the reducing cytoplasm and second, whether the expressed binders can modulate Gdh catalytic activity.

Expression of nine VHH candidates were evaluated to determine whether they could be stably produced in the bacterial cytoplasm. Because the RFantibody framework primarily modified CDRs while preserving the conserved nanobody scaffold, it was anticipated that most candidates would retain the favorable folding and expression properties associated with caplacizumab. Each VHH was cloned into a plasmid under the control of low phosphate induced promoters, which was carried out in two stage microfermentations.^25^ SDS-PAGE results confirmed that 100% (9/9) of the designed VHH variants were successfully expressed in the *E. coli* host (**Figure 4a**). Furthermore, 56% (5/9) of these candidates maintained solubility (**Figure 4b**). Observed variations in expression levels and solubility among candidates likely arise from changes in local CDR sequence composition, which can influence folding kinetics, aggregation propensity. However, the consistent expression across the entire library highlights the inherent biophysical robustness of the caplacizumab-derived scaffold and its resilience to *de novo* CDR grafting.

**Figure 4:**
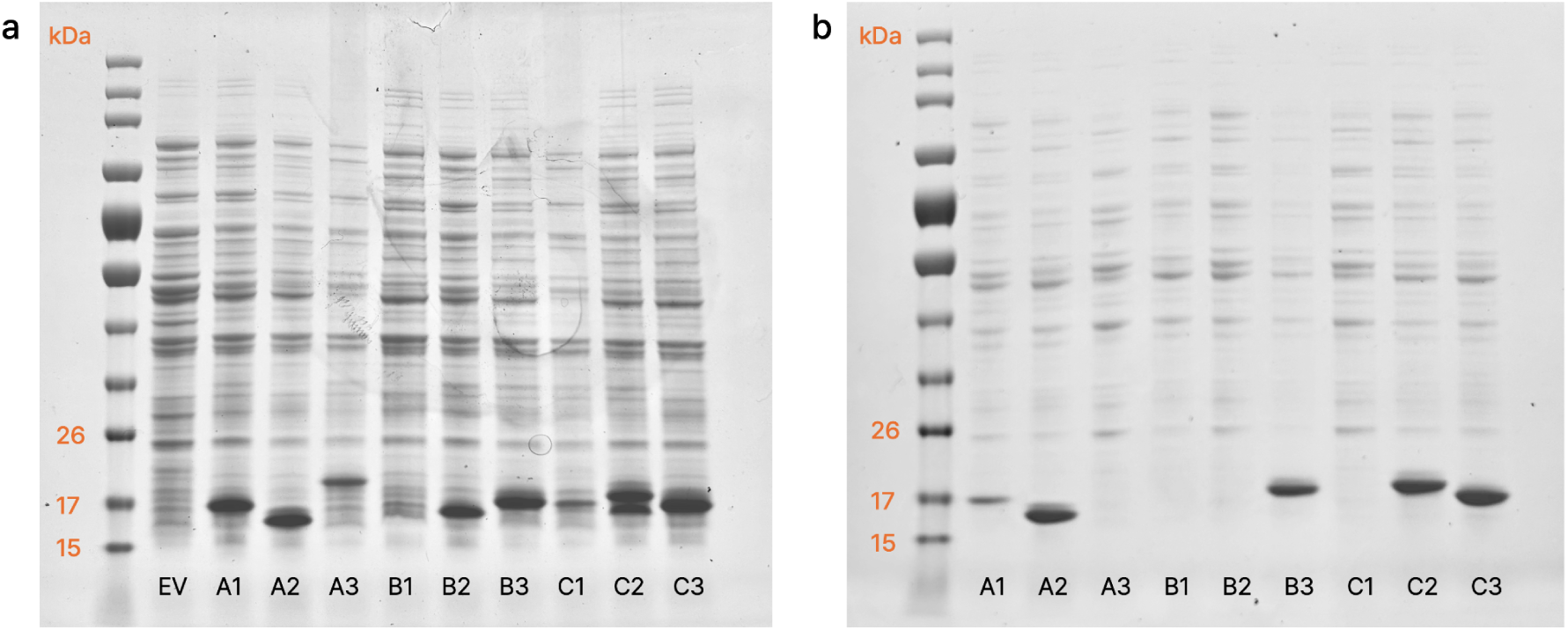
Expression and solubility of *de novo* VHH inhibitors. SDS-PAGE gels showing the (a) total and (b) soluble protein fractions for candidates targeting sites A, B, and C. The Empty Vector (EV) lane serves as a negative control for VHH-specific bands.

To evaluate the inhibitory performance of the nine VHH candidates, they were tested for inhibition of Gdh activity in a lysate-based assay by monitoring NADH formation at 340 nm.^26^ Reactions consisted of E. coli lysate overexpressing Gdh (fixed at 40 ng/µL total protein) combined with a dose–response series of VHH expression lysates ranging from 5 to 80 ng/µL total protein. Dose–response data were fitted to a constrained Hill–Langmuir sigmoid model ^27^ with the top asymptote fixed to the Gdh-only control, and candidates with R² > 0.80 were considered to show dose-dependent inhibition rather than stochastic noise.^28^

Under these criteria, 56% (5/9) of the designs—specifically B1, B2, A2, C1, and A1—surpassed the selection threshold, indicating that the observed reduction in Gdh activity was driven by VHH lysate concentration (**Figure 5a**). To further confirm their inhibitory potential, the kinetic profiles of these five successful hits were evaluated at the maximum tested VHH lysate concentration (80 ng/µL total protein) in the presence of 200 mM D-glucose and 2 mM NAD⁺. As illustrated by the kinetic traces in **Figure 5b**, these designs significantly reduced the rate of NADH formation compared to both the GDH-only positive control and the empty vector (EV) lysate background. Notably, these functional inhibitors target all three functional sites on the enzyme, demonstrating the versatility of the design strategy. Apparent IC₅₀ values were subsequently calculated from the dose–response data via non-linear least squares minimization using the Levenberg-Marquardt algorithm. The resulting apparent IC₅₀ values ranged from 52.9 to 83.3 ng/µL of total protein in the VHH expression lysates (**Figure 5c**).

**Figure 5:**
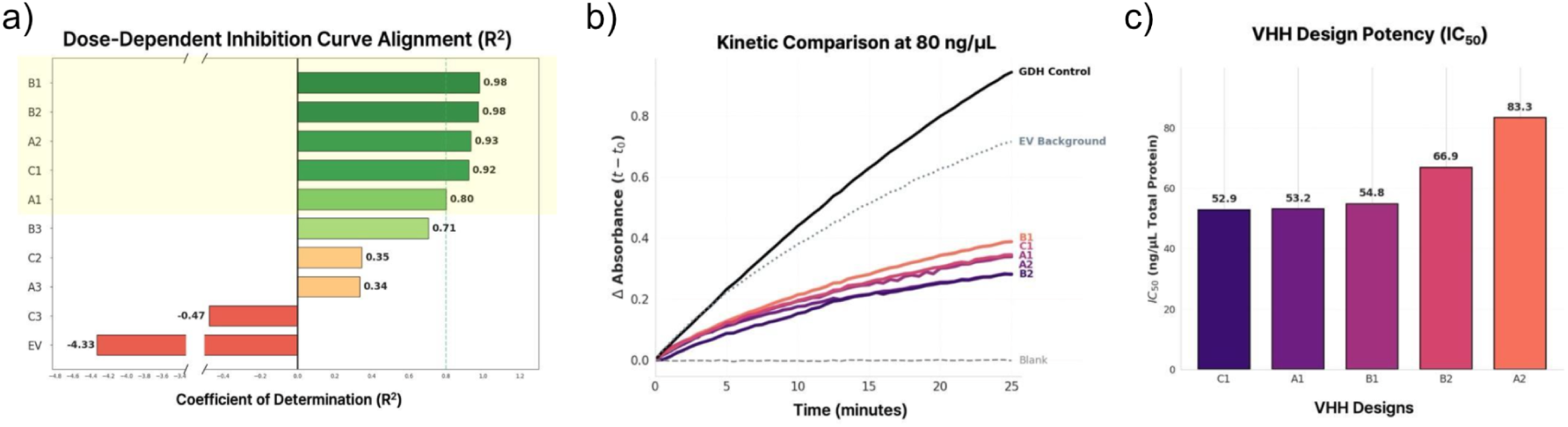
a) Evaluation of dose-dependent inhibition through R^2^ analysis The alignment of inhibition data to a dose-response model was assessed for all nine VHH candidates and the empty vector (EV) control. High R^2^ values (shaded in green) indicate successful dose-dependent inhibition, with B1, B2, A2, and C1 demonstrating excellent fit (R^2^ > 0.90). The dashed green line at R^2^ = 0.80 represents the threshold used to identify candidates with reliable inhibitory behavior. (b & c) Lysate assays for initial functional validation and potency of top-performing VHH inhibitor designs (b) Kinetic progress curves at 80 ng/µL for the five candidates that surpassed the R^2^ > 0.8 threshold for dose-dependent alignment. (c) Potency ranking based on calculated IC_50_ values, ranging from 52.9 to 83.3 ng/µL of total protein.

Following this initial *in vitro* characterization, our next validation involved the expression of these VHH inhibitors in strains producing myoinositol and comparing the impact of VHH based Gdh inhibition with abundance based control over Gdh on myo-inositol production. We leveraged a host we previously reported for optimal myoinositol production strain as illustrated in **Figure 1** above.^15^ This engineered strain of *E. coli* leverages the GBP architecture as well as a deletion of *pgi*, the two-stage induction of a feedback resistant hexokinase, the dynamic reduction in Gdh levels via proteolysis and the expression of the myoinositol biosynthetic pathway comprised of an inositol phosphate synthase and a phosphatase.^15^ We used this strain as a positive control and engineered strains, lacking dynamic proteolysis of Gdh, where each of our lead VHH based inhibitor candidates was integrated into the chromosome behind the hexokinase gene, subject to induction upon phosphate depletion (Refer to **Figure 1b** for an overview of the pathway). We chose the lead candidates based on both soluble expression levels as well as lysate based assays. These strains were each transformed with a plasmid enabling expression of the myo-inositol pathway enzymes (pSMART-MI5) and evaluated for myo-inositol production in two-stage microfermentations. Results are given in **Figure 6**. All three of these VHHs tested for function *in vivo*, led to improved myoinositol production compared to our negative control without any manipulation of Gdh, while one (A2, targeting the substrate binding site), had equivalent performance when to the proteolytic degradation of Gdh.

**Figure 6:**
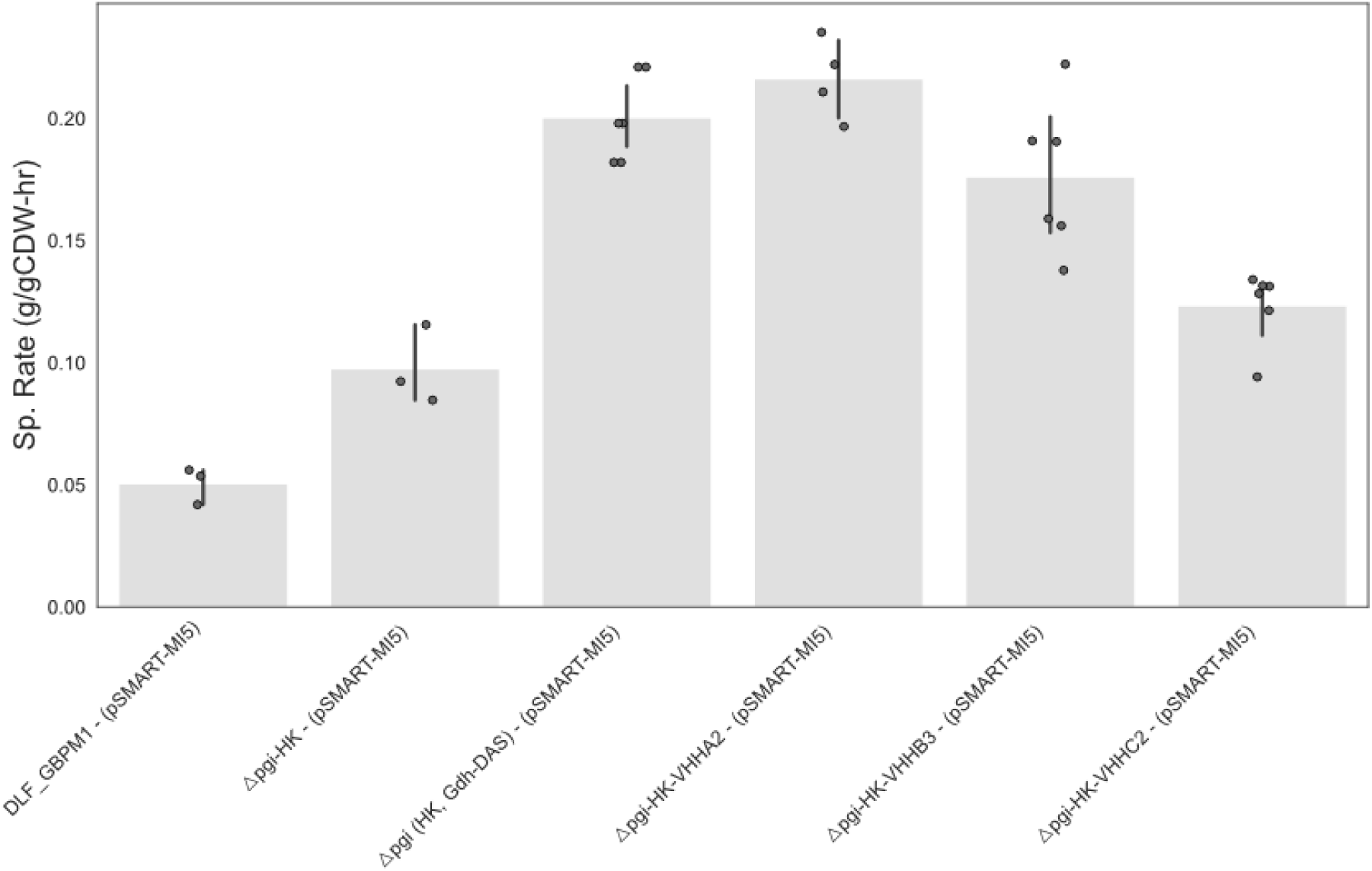
Two-stage production of myo-inositol by dynamic Gdh inhibition due to the engineered VHHs A2, B3 and C2, as compared to dynamic control of Gdh levels using Gdh-DAS+4. The specific myo-inositol production rate for several strains is given from two-stage microfermentations. The strain DLF_GBPM1, without any dynamic control, expressing the myoinositol production pathway from pSMART-MI5 is used as a control. This plasmid enables the low phosphate induction of R-INO1 (inositol-phosphate synthase) and the SuhB phosphatase. ^15^ This strain is further engineered to delete *pgi* as well as overexpress a feedback resistant hexokinase. Additional strains are further engineered for proteolytic degradation of Gdh (Gdh-DAS4) or for the expression of one of the inhibitory VHH candidates.

## Discussion

The successful identification of functional GDH inhibitors and their application to optimize myo-inositol biosynthesis demonstrates the utility of generative protein design in producing programmable metabolic regulators. By enabling the rapid development of direct, activity-level controls, this platform introduces a new layer of tunability, orthogonality, and portability to traditional metabolic engineering.

Flux through a multi-enzyme pathway is dictated by relative enzyme levels, where the optimum for any given node is frequently intermediate. Raising expression out of proportion often accumulates toxic or growth-inhibitory intermediates, necessitating regulatory tools that can precisely hold an intermediate catalytic setpoint. ^29–31^ Established pathway balancing methods attempt to achieve this by tuning transcription, translation, or gene dosage. ^32–34^ While powerful, these upstream tools act indirectly on catalytic rates and are fundamentally constrained by the intrinsic kinetics of protein synthesis and turnover. In growing cultures, repressed enzyme levels are governed primarily by dilution through cell division, making the achieved attenuation an output of the growth rate itself. ^35^

This kinetic inheritance becomes particularly acute in two-stage biomanufacturing processes. Once cells enter a non-dividing stationary production phase, the dilution term vanishes. Because the cell does not compensate by degrading stable enzymes faster, transcriptional repression cannot actively deplete a pre-existing enzyme pool. ^36^ Engineers have relied on induced proteolysis and/or gene silencing, which adds a coarse regulatory layer that is difficult to tune and requires complete re-engineering to adjust. ^15,37–39^ Compounding these kinetic limitations is the sheer combinatorial burden of strain construction. Because upstream regulatory setpoints are structurally entangled with the genetic context, balancing multiple enzymes requires the iterative modification of promoters, ribosome binding sites, or genomic loci. Every candidate setpoint demands a separate strain to be cloned and assayed, transforming pathway optimization into an expensive combinatorial search. ^40,41^

In contrast, binder-mediated inhibition provides direct, continuous control over enzyme activity by targeting the already-folded protein. We demonstrated this tunability directly, as the three VHHs evaluated in microfermentations produced a graded series of specific myo-inositol production rates of 0.22 (A2), 0.176 (B3), and 0.123 (C2) g gCDW⁻¹ h⁻¹ (Figure 6). This established a 1.9-fold range that symmetrically bracketed the Gdh-DAS+4 proteolysis control (0.204 g gCDW⁻¹ h⁻¹). Crucially, our panel of binders achieved this operational range in a single round of design, bypassing any need to modify the promoter, copy number, or genomic context of Gdh. Supported by *in vitro* dose–response data demonstrating graded inhibition (IC₅₀ values ranging from 52.9 to 83.3 ng µL⁻¹), this framework functions as a molecular rheostat, fundamentally streamlining the pathway balancing process.

Designed binders also introduce a layer of modularity by enabling orthogonal regulation within a single host. In multiplexed metabolic engineering, traditional protein-level actuators, such as degron systems, lack structural independence; they route all tagged substrates through shared host proteases. This generates processing queues that inadvertently couple the degradation dynamics of previously distinct metabolic networks. ^37,38^ Such regulatory cross-talk is especially detrimental in two-stage architectures where substrates are delivered to the protease simultaneously in a single pulse, meaning the introduction of an *n+1* th target fundamentally shifts the operational setpoints of the existing *n* targets, forcing system-wide re-optimization. While transcriptional tools like CRISPRi multiplex more gracefully,^42^ they remain abundance-level actuators constrained by the kinetic delays of stationary-phase dilution. Because a designed binder specifically occludes its target surface without competing for shared cellular machinery, regulatory events remain entirely decoupled. This inherent orthogonality permits the independent control of multiple metabolic nodes, reducing complex, high-dimensional pathway balancing into independent one-dimensional steps without requiring modifying chromosomal tags.

Beyond this intra-host modularity, the structural independence of designed binders addresses the pervasive challenge of cross-species portability. ^43–45^ Because these *de novo* inhibitors target biophysical structures and interaction interfaces rather than relying on host-specific genetic sequences, they function as host-agnostic regulators.^14,46^ Where the targeted surface is conserved, a single inhibitor can in principle modulate the same protein node across diverse species, and the breadth of that coverage is itself becomes a design choice: a camelid single-domain antibody raised against trypanosomatid pyruvate kinase inhibits the parasite enzymes while sparing the host orthologue.^14^ This portability circumvents the need for host-compatible genetic infrastructure or extensive genomic integration for each new model.^47,48^ The utility of this portability extends well beyond industrial metabolic engineering and into fundamental microbiology. In this broader context, these *de novo* binders can be deployed as host-agnostic probes to interrogate non-model organisms. A major bottleneck in functional genomics is that many organisms, such as human gut commensals or environmental isolates, lack established genetic modalities.^48,49^ By operating directly at the protein level, these probes enable the precise perturbation and study of physiology in intractable systems where complex genetic circuits remain undeveloped, ^50^ ultimately allowing conserved metabolic architectures to be explored in organisms that are otherwise genetically inaccessible.

The integration of generative protein design provides a powerful new approach to metabolic engineering by shifting the focus from genetic manipulation to direct biophysical control. By introducing designed enzyme inhibitors, this framework equips engineers with methodologies that offer precise tunability, strict orthogonality, and broad cross-species portability. As computational protein design continues to scale, the rapid generation of these protein-level actuators not only promises to streamline the optimization of complex microbial cell factories but also establishes a universal paradigm for interrogating uncharted biological systems.

## Acknowledgements

We would like to acknowledge NSF # 2533067 and support from the North Carolina Biotechnology Center.

## Author Contributions

Y. Kim constructed strains and plasmids, performed microfermentations and computational designs. P. Sarkar constructed strains, performed cloning expressions and microfermentations. C. Yeo performed cloning and expression. M. Golovsky performed analytical analyses. M.D. Lynch designed experiments. All authors analyzed results, wrote, revised and edited the manuscript.

## Conflicts of Interest

M.D. Lynch has a financial interest in DMC Biotechnologies, Inc., and Roke Biotechnologies, LLC.

## Methods

### De Novo VHH Binder Generation Using RFantibody

RFantibody model developed in Baker lab, with small modification, was used for design pool generation.^19^ The pipeline begins with the specification of four inputs: the target protein sequence and structure, the epitope residues, and an antibody scaffold structure. Based on these inputs, RFdiffusion samples candidate antibody backbone conformations that position the CDRs near the designated epitope on the target protein surface. During this diffusion process, the global architecture of the antibody scaffold is preserved while the CDR regions are allowed to adopt new conformations capable of forming a binding interface with the target protein. This generative step enables exploration of diverse antibody binding geometries consistent with the structural constraints of the chosen scaffold.

Following backbone generation, ProteinMPNN designs and optimizes amino acid sequences conditioned on both the backbone geometry, allowing the CDR regions to acquire sequences predicted to stabilize the newly generated antigen-binding interface. In this implementation, we modified the original framework to utilize ProteinMPNN soluble weights ^51^ rather than standard vanilla weights, guiding the sequence design toward increased solubility. The resulting designs are subsequently evaluated using an antibody-fine-tuned RoseTTAFold2 (RF2) model. In this step, RF2 refolds the designed antibody-antigen complexes and assesses whether the predicted structure remains consistent with the originally generated backbone configuration. Designs that maintain the highest structural agreement between the designed and predicted structures are selected as candidate binders.

To prepare the inputs for the RFantibody framework, the Gdh structure, target epitopes, and a VHH scaffold were identified and refined. Because no experimentally resolved crystal structure is currently available for the Gdh enzyme used in this study, the AlphaFold-predicted structure of *B. cereus* Gdh was used as the structural target. VHH scaffold derived from the nanobody caplacizumab (PDB: 7EOW) was used as the antibody framework for all designs. The original PDB structure contains two monomers connected via a trialanine linker, where the linker and one monomer were removed, and the resultant monomeric unit was used as the design scaffold. Residues corresponding to all three CDRs—CDR1 (residues 26–35), CDR2 (50–66), and CDR3 (99–117)–-were redesigned with RFantibody, while the remaining framework residues were held constant to preserve scaffold stability. Under these conditions, 300 *de novo* VHH designs were generated for each target epitope, which were subsequently subjected to *in silico* screening.

### MM/GBSA-Based Initial Screening and MD Analysis

Each VHH-Gdh complex output from RFantibody underwent a MD relaxation simulation. Structures were parameterized with AMBER99SB-ILDN and solvated with TIP3P water in a rhombic dodecahedral box (1.0 nm minimum solute–wall distance), then neutralized with counterions. After steepest-descent minimization (≤50,000 steps, 2000 kJ mol⁻¹ nm⁻¹ force tolerance), position-restrained equilibration was performed in GROMACS for 20 ps NVT (velocity-rescale, 300 K) followed by 50 ps NPT with the Berendsen and 50 ps with the Parrinello–Rahman barostat (1 bar). Unrestrained production ran for 20 ps with a 2 fs time step, LINCS constraints on hydrogen bonds, PME electrostatics, and 1.0 nm cutoffs.

Binding free energies were then calculated using the gmx_MMBSA package. For each system, the trajectory was centered and processed to define three groups: receptor, ligand, and complex. MM/GBSA energies were computed across 20 frames extracted from the equilibrated trajectory, and the average value was used as the predicted binding free energy. The energy decomposition consisted of molecular mechanics interaction energies (van der Waals and electrostatic contributions) combined with implicit solvent terms representing polar and nonpolar solvation energies. The generalized Born model (igb = 5) was used for the polar solvation component, and a physiological salt concentration was included to approximate experimental conditions.

For each binding site, candidate binders were ranked according to the predicted binding free energy, and the three with the lowest ΔG values were carried forward for assessment of structural stability under the same protocol, except that unrestrained production was extended to 10 ns.

### Strain Construction, Plasmid Cloning and Expression

All host strains were constructed using standard recombineering methods as previously described.^52^ Strains used in this study are listed in **Table S2 (**Strain List) and **S3** (Synthetic DNA) (see Supplementary materials). Synthetic DNA fragments encoding the designed VHH sequences, **Table S1,** were cloned into pSMART-HCKan vector (Lucigen, WI) using Gibson Assembly. The inserted sequences corresponded to the variable region spanning from the beginning of CDR1 to the end of CDR3. Plasmid assembly was performed using the NEBuilder® HiFi DNA Assembly Master Mix according to the manufacturer’s instructions (New England Biolabs, MA). All plasmid constructs were verified by DNA sequencing (Azenta Life Sciences, MA).

Expression constructs were transformed into an autolysis *E. coli* strain. Transformants were selected on Luria Broth (LB) agar plates supplemented with kanamycin (35 µg/mL). Four colonies were used to inoculate 5 mL LB medium containing kanamycin and grown overnight at 37 ℃ with shaking.

For protein expression, 1% (v/v) of the overnight culture was transferred into a 250 mL baffled shake flask containing 30 mL AB media supplemented with 20 mL supplemented with kanamycin and incubated at 37 ℃ with shaking until the culture reached an OD_600nm_ of 10-15. The AB media was prepared according to the protocol described by Mormino et al. ^3^

Following incubation, cells were harvested by centrifugation at 4,000 rpm for 15 min. The resulting cell pellets were subjected to freeze–thaw cycles to disrupt the cells. For the VHH designs, crude lysates were collected directly for initial assays. For the Gdh enzyme, lysates were clarified by centrifugation at 4,000 rpm for 15 min to remove cellular debris, and the resulting supernatant was used for downstream assays.

### Lysate Inhibitor Assays

The inhibitory activity of nine VHH variants was evaluated in 96-well plates using raw cell lysates. Each reaction contained E. coli lysate overexpressing Gdh standardized to 40 ng/µL total protein, VHH lysate across a 5 to 80 ng/µL dose-response series, 200 mM D-glucose, and 2 mM NAD+ in 50 mM Tris-HCl at pH 8.0. Following spectrophotometric quantification of Gdh activity via NAD+ reduction to NADH at 340 nm^26^ against inhibitor-free and buffer controls, dose-response data were fitted to a constrained Hill-Langmuir sigmoid using four-parameter logistic regression^27^. This model was simplified to a two-parameter fit by fixing the bottom asymptote to zero and the maximum velocity to the positive control. Non-linear least squares minimization was executed via the Levenberg-Marquardt algorithm, applying bound constraints to the IC_50_ from 0.01 to 5000 ng/µL and the Hill slope from 0.1 to 10. Finally, an R^2^ threshold greater than 0.80 was applied to distinguish true dose-dependent inhibition from stochastic noise^28^.

### Fermentations

Minimal media microfermentations were performed as previously described.^15,25^ For production of ¹³C-labeled myo-inositol, the protocol was modified such that cells were inoculated into SM10 no-phosphate media containing ¹³C-glucose after the wash step.

### Analytical methods

For myo-inositol quantification, a 15 minute UPLC-MS/MS method was used as recently described.^15^ Briefly, separation was performed using an Acquity BEH Amide column (2.1 × 150 mm, 1.7 μm; Cat. no. 186004802, Waters Corp., MA, USA) maintained at 65 °C. The isocratic mobile phase consisted of 80% (v/v) acetonitrile and 20% (v/v) water containing 5 mM ammonium formate and 0.06% (v/v) ammonium hydroxide,with a flowe rate of 0.75 mL min⁻¹. The sample injection volume was 5 μL. Separations were performed using an Acquity H-Class UPLC integrated with a XevoTM TQD Mass spectrometer (Waters Corp., Milford, MA. USA). ¹³C₆-Myo-inositol was used as the internal standard for myo-inositol. MS/MS parameters, including multiple reaction monitoring (MRM) transitions, were as follows: myo-inositol 178.8 > 86.8 (cone voltage, 36 V; collision energy, 14 eV); ¹³C myo inositol 184.8 > 89.98 (cone voltage, 30V, collision energy, 15 ev). Peak integration and further analysis was performed using MassLynx v4.1 software. Glucose concentrations in microfermentation and bioreactor samples were measured using a UPLC system (Acquity H-Class, Waters Corp., MA, USA) equipped with a 2414 Refractive Index (RI) detector. Chromatographic separation was achieved on a Rezex ROA-Organic Acid H⁺ (8%) column (300 × 7.8 mm; Cat. no. 00H-0138-K0, Phenomenex, Inc., CA, USA) maintained at 50 °C. The isocratic mobile phase consisted of 5 mM sulfuric acid at 0.5 mL min⁻¹ for 35 min, with an injection volume was 10 μL. To maintain linearity within the analytical range, samples were diluted 5-fold (microfermentation) or 10–20-fold (bioreactor) with deionized water prior to analysis.

## References

1. Hartline, C. J., Schmitz, A. C., Han, Y. & Zhang, F. Dynamic control in metabolic engineering: Theories, tools, and applications. Metab. Eng. 63, 126–140 (2021).

2. Zhang, F., Carothers, J. M. & Keasling, J. D. Design of a dynamic sensor-regulator system for production of chemicals and fuels derived from fatty acids. Nat. Biotechnol. 30, 354–359 (2012).

3. Menacho-Melgar, R. et al. Scalable, two-stage, autoinduction of recombinant protein expression in E. coli utilizing phosphate depletion. Biotechnol. Bioeng. 117, 2715–2727 (2020).

4. Hennigan, J. N., Menacho-Melgar, R., Sarkar, P., Golovsky, M. & Lynch, M. D. Scalable, robust, high-throughput expression & purification of nanobodies enabled by 2-stage dynamic control. Metab. Eng. 85, 116–130 (2024).

5. Ceroni, F. et al. Burden-driven feedback control of gene expression. Nat. Methods 15, 387–393 (2018).

6. Soma, Y., Tsuruno, K., Wada, M., Yokota, A. & Hanai, T. Metabolic flux redirection from a central metabolic pathway toward a synthetic pathway using a metabolic toggle switch. Metab. Eng. 23, 175–184 (2014).

7. Burg, J. M. et al. Large-scale bioprocess competitiveness: the potential of dynamic metabolic control in two-stage fermentations. Curr. Opin. Chem. Eng. 14, 121–136 (2016).

8. Nielsen, J. & Keasling, J. D. Engineering cellular metabolism. Cell 164, 1185–1197 (2016).

9. Qi, L. S. et al. Repurposing CRISPR as an RNA-guided platform for sequence-specific control of gene expression. Cell 152, 1173–1183 (2013).

10. Jobling, S. A. et al. Immunomodulation of enzyme function in plants by single-domain antibody fragments. Nat. Biotechnol. 21, 77–80 (2003).

11. Conrath, K. E. et al. Β-lactamase inhibitors derived from single-domain antibody fragments elicited in the *camelidae*. Antimicrob. Agents Chemother. 45, 2807–2812 (2001).

12. De Genst, E. et al. Molecular basis for the preferential cleft recognition by dromedary heavy-chain antibodies. Proc. Natl. Acad. Sci. U. S. A. 103, 4586–4591 (2006).

13. Oyen, D., Srinivasan, V., Steyaert, J. & Barlow, J. N. Constraining enzyme conformational change by an antibody leads to hyperbolic inhibition. J. Mol. Biol. 407, 138–148 (2011).

14. Pinto Torres, J. E., et al. Allosteric inhibition of trypanosomatid pyruvate kinases by a camelid single-domain antibody. Elife 13, RP100066 (2025).

15. Yano, U., Sarkar, P., Golovsky, M. & Lynch, M. D. Efficient Myoinositol biosynthesis from glucose through gluconate bypass of glycolysis. Bioresour. Technol. 464, 135959 (2026).

16. Yano, U., Sarkar, P. & Lynch, M. D. Engineering a gluconate bypass carbon entry architecture for robust stationary phase biomanufacturing. Metab. Eng. 98, 102508 (2026).

17. Baik, S.-H., Michel, F., Aghajari, N., Haser, R. & Harayama, S. Cooperative effect of two surface amino acid mutations (Q252L and E170K) in glucose dehydrogenase from Bacillus megaterium IWG3 on stabilization of its oligomeric state. Appl. Environ. Microbiol. 71, 3285–3293 (2005).

18. Yamamoto, K. et al. Crystal structure of glucose dehydrogenase from Bacillus megaterium IWG3 at 1.7 A resolution. J. Biochem. 129, 303–312 (2001).

19. Bennett, N. R. et al. Atomically accurate de novo design of antibodies with RFdiffusion. Nature 1–11 (2025).

20. Genheden, S. & Ryde, U. The MM/PBSA and MM/GBSA methods to estimate ligand-binding affinities. Expert Opin. Drug Discov. 10, 449–461 (2015).

21. Hou, T., Wang, J., Li, Y. & Wang, W. Assessing the performance of the MM/PBSA and MM/GBSA methods. 1. The accuracy of binding free energy calculations based on molecular dynamics simulations. J. Chem. Inf. Model. 51, 69–82 (2011).

22. Chevalier, A. et al. Massively parallel de novo protein design for targeted therapeutics. Nature 550, 74–79 (2017).

23. Maiorov, V. N. & Crippen, G. M. Significance of root-mean-square deviation in comparing three-dimensional structures of globular proteins. J. Mol. Biol. 235, 625–634 (1994).

24. Lobanov, M. I., Bogatyreva, N. S. & Galzitskaia, O. V. Radius of gyration is indicator of compactness of protein structure. Mol. Biol. (Mosk.) 42, 701–706 (2008).

25. Li, S. et al. 2-stage microfermentations. Metab. Eng. Commun. 18, e00233 (2024).

26. Horecker, B. L. & Kornberg, A. The extinction coefficients of the reduced band of pyridine nucleotides. J. Biol. Chem. 175, 385–390 (1948).

27. Goutelle, S. et al. The Hill equation: a review of its capabilities in pharmacological modelling. Fundam. Clin. Pharmacol. 22, 633–648 (2008).

28. Inglese, J. et al. Quantitative high-throughput screening: a titration-based approach that efficiently identifies biological activities in large chemical libraries. Proc. Natl. Acad. Sci. U. S. A. 103, 11473–11478 (2006).

29. Nowroozi, F. F. et al. Metabolic pathway optimization using ribosome binding site variants and combinatorial gene assembly. Appl. Microbiol. Biotechnol. 98, 1567–1581 (2014).

30. Shin, J., South, E. J. & Dunlop, M. J. Transcriptional tuning of mevalonate pathway enzymes to identify the impact on limonene production in Escherichia coli. ACS Omega 7, 18331–18338 (2022).

31. Dwijayanti, A., Yeoh, J. W., Zhang, C., Poh, C. L. & Lautier, T. Optimizing HMG-CoA synthase expression for enhanced limonene production in Escherichia coli through temporal transcription modulation using optogenetics. ACS Synth. Biol. 13, 3621–3634 (2024).

32. Salis, H. M. The ribosome binding site calculator. Methods Enzymol. 498, 19–42 (2011).

33. Lian, J., Jin, R. & Zhao, H. Construction of plasmids with tunable copy numbers in Saccharomyces cerevisiae and their applications in pathway optimization and multiplex genome integration: Plasmid Copy Number Engineering. Biotechnol. Bioeng. 113, 2462–2473 (2016).

34. Zhu, P., Molina Resendiz, M., von Ossowski, I. & Scheller, S. A promoter-RBS library for fine-tuning gene expression in Methanosarcina acetivorans. Appl. Environ. Microbiol. 90, e0109224 (2024).

35. Liu, D., Mannan, A. A., Han, Y., Oyarzún, D. A. & Zhang, F. Dynamic metabolic control: towards precision engineering of metabolism. J. Ind. Microbiol. Biotechnol. 45, 535–543 (2018).

36. Gupta, M. et al. Global protein turnover quantification in Escherichia coli reveals cytoplasmic recycling under nitrogen limitation. Nat. Commun. 15, 5890 (2024).

37. Cookson, N. A. et al. Queueing up for enzymatic processing: correlated signaling through coupled degradation. Mol. Syst. Biol. 7, 561 (2011).

38. Butzin, N. C. & Mather, W. H. Crosstalk between diverse synthetic protein degradation tags in Escherichia coli. ACS Synth. Biol. 7, 54–62 (2018).

39. Peng, B., Nielsen, L. K., Kampranis, S. C. & Vickers, C. E. Engineered protein degradation of farnesyl pyrophosphate synthase is an effective regulatory mechanism to increase monoterpene production in Saccharomyces cerevisiae. Metab. Eng. 47, 83–93 (2018).

40. Opgenorth, P. et al. Lessons from two Design-Build-Test-learn cycles of dodecanol production in Escherichia coli aided by machine learning. ACS Synth. Biol. 8, 1337–1351 (2019).

41. Heo, Y. B., Ko, S. C., Keasling, J. D. & Woo, H. M. Techno-economic assessment-guided biofoundry for microbial strain development. Trends Biotechnol. 44, 1054–1078 (2026).

42. Zhao, Y. et al. CRISPR/dCas9-mediated multiplex gene repression in Streptomyces. Biotechnol. J. 13, e1800121 (2018).

43. Del Vecchio, D. Modularity, context-dependence, and insulation in engineered biological circuits. Trends Biotechnol. 33, 111–119 (2015).

44. Tas, H., Grozinger, L., Stoof, R., de Lorenzo, V. & Goñi-Moreno, Á. Contextual dependencies expand the re-usability of genetic inverters. Nat. Commun. 12, 355 (2021).

45. Du, J., Yuan, Y., Si, T., Lian, J. & Zhao, H. Customized optimization of metabolic pathways by combinatorial transcriptional engineering. Nucleic Acids Res. 40, e142 (2012).

46. Watson, J. L. et al. De novo design of protein structure and function with RFdiffusion. Nature 620, 1089–1100 (2023).

47. Yan, Q. & Fong, S. S. Challenges and advances for genetic engineering of non-model bacteria and uses in consolidated bioprocessing. Front. Microbiol. 8, 2060 (2017).

48. Fatma, Z., Schultz, J. C. & Zhao, H. Recent advances in domesticating non-model microorganisms. Biotechnol. Prog. 36, e3008 (2020).

49. Zheng, L. et al. Genome engineering of the human gut microbiome. J. Genet. Genomics 51, 479–491 (2024).

50. Böldicke, T. Single domain antibodies for the knockdown of cytosolic and nuclear proteins: Single Domain Antibodies Inhibit Cytosolic/Nuclear Proteins. Protein Sci. 26, 925–945 (2017).

51. Goverde, C. A. et al. Computational design of soluble and functional membrane protein analogues. Nature 631, 449–458 (2024).

52. Li, X.-T., Thomason, L. C., Sawitzke, J. A., Costantino, N. & Court, D. L. Positive and negative selection using the tetA-sacB cassette: recombineering and P1 transduction in Escherichia coli. Nucleic Acids Res. 41, e204 (2013).

