## Supplemental Materials for "Two-stage Dynamic Control Enabled by Computationally Designed Nanobody Based Enzyme Inhibitors"

**Table S1:** Plasmids used in this study

| Plasmid | Insert | Ori | Res | Addgene | Source |
|---|---|---|---|---|---|
| pSMART-HC-Kan | None | colE1 | Kan | N/A | Lucigen |
| pSIM5 | Recombineering genes | pSC101ts | Cm | N/A | Court Lab |
| pSMART-MI5 | phoAp-suhB-yibDp-rino1 | colE1 | Kan | N/A | (Yano et al. 2026) |
| pCASCADE-ev | empty gRNA control | p15a | Cm | 65821 | (Li et al., 2020) |
| pSMART-gdh | yibDp-gdh-ALFA | colE1 | Kan | N/A | This study |
| pSMART-GI-VHH-A1 | yibDp-VHH-A1 | colE1 | Kan | N/A | This study |
| pSMART-GI-VHH-A2 | yibDp-VHH-A2 | colE1 | Kan | N/A | This study |
| pSMART-GI-VHH-A3 | yibDp-VHH-A3 | colE1 | Kan | N/A | This study |
| pSMART-GI-VHH-B1 | yibDp-VHH-B1 | colE1 | Kan | N/A | This study |
| pSMART-GI-VHH-B2 | yibDp-VHH-B2 | colE1 | Kan | N/A | This study |

| | | | | | |
|---|---|---|---|---|---|
| pSMART-GI-VHH-B3 | yibDp-VHH-B3 | colE1 | Kan | N/A | This study |
| pSMART-GI-VHH-C1 | yibDp-VHH-C1 | colE1 | Kan | N/A | This study |
| pSMART-GI-VHH-C2 | yibDp-VHH-C2 | colE1 | Kan | N/A | This study |
| pSMART-GI-VHH-C3 | yibDp-VHH-C3 | colE1 | Kan | N/A | This study |

**Table S2:** Strains used in this study

| Strain | Genotype | Source |
|---|---|---|
| DLF_GBPM1 | F-, λ-, Δ(araD-araB)567, lacZ4787(del)(::rrnB-3) , rph-1, Δ(rhaD-rhaB)568, hsdR514, ΔackA-pta, ΔpoxB, ΔpflB, ΔldhA, ΔadhE, ΔiclR, ΔarcA, ΔsspB::frt, Δcas3:: ugpBp-sspB-yibDp-casA, ΔptsI/crr::EM7-galP-ampR, ΔgntR::EM7-gdh-gnl-zeoR | (Yano et al. 2026) |
| DLF_GBPM3 | DLF_GBPM1, Δpgi::gentR | (Yano et al. 2026) |
| DLF_GBPM5 | DLF_GBPM1, Δpgi::gentR, gdh-DAS+4-puroR | (Yano et al. 2026) |
| DLF_GBPM7 | DLF_GBPM1, Δpgi::gentR, ΔgalR::yibDp-hk1-specR | (Yano et al. 2026) |
| DLF_GBPM9 | DLF_GBPM1, Δpgi::gentR, gdh-DAS+4-puroR, ΔgalR::yibDp-hk1-specR | (Yano et al. 2026) |
| DLF_YK01 | DLF_GBPM1, Δpgi::gentR, ΔgalR::yibDp-hk1-vhhA2 | This study |
| DLF_YK02 | DLF_GBPM1, Δpgi::gentR, ΔgalR::yibDp-hk1-vhhB3 | This study |
| DLF_YK03 | DLF_GBPM1, Δpgi::gentR, ΔgalR::yibDp-hk1-vhhC2 | This study |

Li, S., Ye, Z., Lebeau, J., Moreb, E.A., Lynch, M.D., 2020. Dynamic control over feedback regulation improves stationary phase fluxes in engineered E. coli. bioRxiv. https://doi.org/10.1101/2020.07.26.219949

Yano, U., Sarkar, P., Lynch, M.D., 2025. Engineering orthogonal carbon dissimilation: A gluconate bypass platform for robust stationary-phase biomanufacturing. bioRxiv. https://doi.org/10.64898/2025.12.23.696260

Ye, Z., Moreb, E.A., Li, S., Lebeau, J., Menacho-Melgar, R., Munson, M., Lynch, M.D., 2021. Escherichia coli Cas1/2 Endonuclease Complex Modifies Self-Targeting CRISPR/Cascade Spacers Reducing Silencing Guide Stability. ACS Synth. Biol. 10, 29–37.
